# Microtubule networks under large deformations

**DOI:** 10.64898/2026.12.01.770496

**Authors:** Claudia Marcelli, Raffaele Mendozza, Kristian A. T. Pajanonot, Vinay Vaibhav, Yuzhen Feng, Peter Sollich, Sarah Köster

## Abstract

Microtubules are the stiffest of the cytoskeletal filaments. When assembled into networks, they yield under large, unidirectional deformations. However, the microscale response of these networks to large-amplitude cyclic deformations is not fully understood. We address this question by active microrheology using optical tweezers. Consistent with macrorheology, we find that microtubules yield under unidirectional deformation, but undergo transient stiffening under large-amplitude cyclic deformation. Using a coarse-grained modeling approach that captures the average behavior of microtubule networks for both experimental approaches, we conclude that local stiffening under cyclic deformations arises from diffusion-like rearrangements.

---

Microtubules (MTs) are hollow cylindrical biopolymers with a diameter of *∼* 25 nm, a length that varies from a few to tens of micrometers and a persistence length on the order of millimeters.^1,2^ Together with actin and intermediate filaments, MTs are the main components of the cytoskeleton. Each of these filament types has unique mechanical properties and MTs are the stiffest among them,^2,3^ making them an excellent model system for rod-like polymers.^4,5^

When exposed to small deformations, MT networks behave as soft solids, with their dynamic moduli showing little dependence on the applied frequency;^4^ however, under large unidirectional deformations they undergo a yielding transition that changes their mechanical response from solid-like to liquid-like.^4,6^ This yielding transition has also been observed at the microscale, in pure MT networks, using optical tweezers^7^ and in crosslinked MT networks using magnetic tweezers.^8^ Interestingly, yield materials can regain their solid-like behavior when the imposed large unidirectional deformation stops or its direction is reversed. ^9^ Large-amplitude cyclic deformations can be applied to study this reversible transition: the material is then expected to undergo repeated solid-fluid-solid transitions over time, eventually reaching a steady state in which emergent mechanical behavior can be observed that is complementary to that seen under large unidirectional deformations. However, to the best of our knowledge, MT response under large-amplitude cyclic deformations is still poorly characterized. Here, we expose MT networks to both unidirectional and cyclic deformations and reveal that in the latter case, the response cannot be reduced to a simple plastic description. Instead, MT networks undergo local stiffening under large-amplitude cyclic deformations. We propose a minimal model based on a dense solution of non-interacting particles to qualitatively capture the experimentally observed response.

We embed passivated polystyrene beads (diameter 2 *µ*m) in networks of GMPCPP-stabilized MTs polymerized to a mesh size *ξ* = 350 nm.^4^ We use these beads to perform active microrheology (AMR) experiments and displace them within the networks while recording the force required to move the beads. First, a strain ramp (SR) protocol, illustrated in Fig. 1(a), is applied to probe the response of the material to a unidirectional deformation. ^10^ The stage is moved at a constant velocity 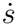 to a final displacement *s*_*max*_ = 40 *µ*m, chosen to be considerably larger than the estimated system mesh size. The applied velocity is varied over more than 2 orders of magnitude, from 0.1 to 40 *µ*m/s. Probing the material response to large deformations at different 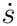 allows us to study the non-linear rheology and reveal potential non-Newtonian flow behavior, such as shear-thinning or shear-thickening effects. Second, we apply an oscillatory shear (OS) protocol, illustrated in Fig. 1(b), to investigate the material response to large-amplitude cyclic deformations. The stage is driven in a sinusoidal manner with *s* = *A* sin(2*πft*). We vary both the frequency *f* and the amplitude *A* of the oscillation to study how the viscoelastic spectrum evolves under cyclic deformation.

**Figure 1:**
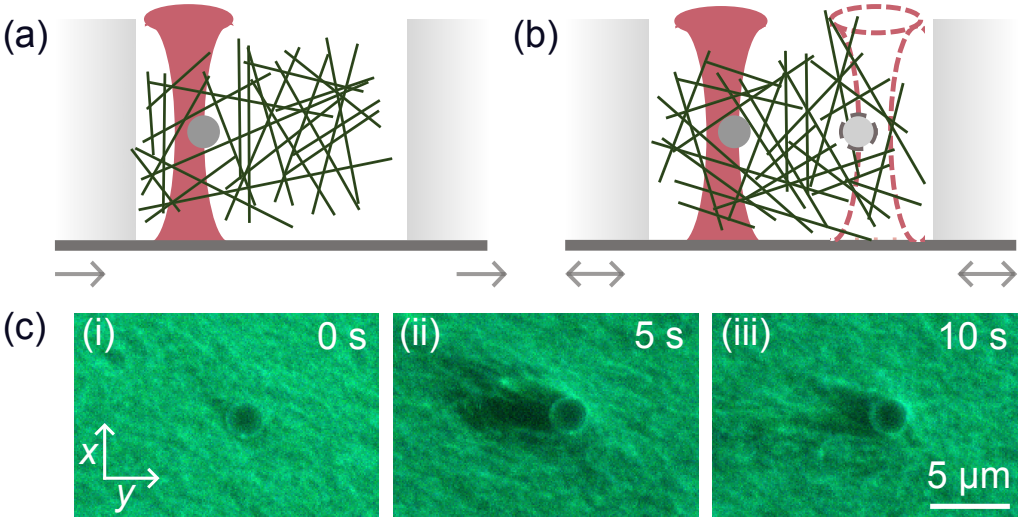
(a) Schematic of the SR experiment: a bead embedded in a MT network is trapped by the optical tweezers while the nanostage is displaced unidirectionally. (b) Schematic of the OS experiment: the nanostage is driven in a sinusoidal manner. (c) Confocal image series showing the network during an SR experiment with 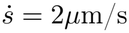: (i) before the start, (ii) at displacement *s* = 10 *µ*m and (iii) at *s* = 20 *µ*m.

To track changes in MT density during mechanical perturbation we perform independent experiments for selected conditions and acquire confocal scans for both the SR and OS protocols (see Sec. I in the Supplemental Material^11^ for details of the experimental methods). This approach allows us to relate the local density variations to the mechanical response of the material. Figure 1(c,i) shows the network before any deformation is applied (time *t* = 0 s), and (c,ii) and (c,iii) show the perturbed network. Initially (*t* = 5 s), a void is created “behind” the bead, and as the stage continues to move (*t* = 10 s), the network reorganizes and partially fills the void.

The corresponding average forces recorded with the SR protocol, for different velocities 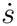, are shown in Fig. 2(a). For all 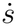, the measured force-displacement curves show three regimes: (i) an initial elastic regime where the force increases linearly with displacement, followed by (ii) a pre-yielding regime in which *F* starts to deviate from the linear response by softening, and (iii) finally, a plastic flow regime in which *F* reaches a plateau. This behavior is consistent with observations for stabilized MTs in macrorheology^4,6^ and microrheology^7,8^ experiments. In our AMR experiments, probing the response across different 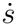 reveals that the transitions between the different regimes, i.e., elastic (i) to pre-yielding (ii), and pre-yielding (ii) to yielding (iii), show little to no dependence on the applied 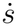. In contrast, the average force *F*_plateau_ reached during the plastic regime [Fig. 2(a,iii)] does depend on 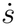, with Fig. 2(b) demonstrating that MT networks behave as non-Newtonian fluids. Quantitatively, the material response in this regime can be represented by a Herschel-Bulkley (HB) model with exponent *n* = 0.5,^12^ see dashed line in Fig. 2(b). This exponent value indicates shear thinning behavior, in agreement with Ref.^13^ Moreover, it is consistent with the prediction of a kinetic-elastoplastic model, ^14,15^ allowing us to extract a characteristic relaxation time scale of the system *τ*_stress_ = 0.05 s.^16^ A similar time scale can be obtained independently by analyzing the crossover of the frequency-dependent storage (*G*^*′*^) and loss (*G*^*′′*^) moduli as obtained in the OS protocol^17^ at fixed *A* = 5 *µ*m. More precisely, we consider the microscale analogues of the storage and loss modulus and extrapolate a crossover time of 0.06 s, as shown in Fig. S2 in the Supplemental Material. ^11^ This crossover time is comparable with the one found with 1-point passive microrheology in MT networks.^5^

**Figure 2:**
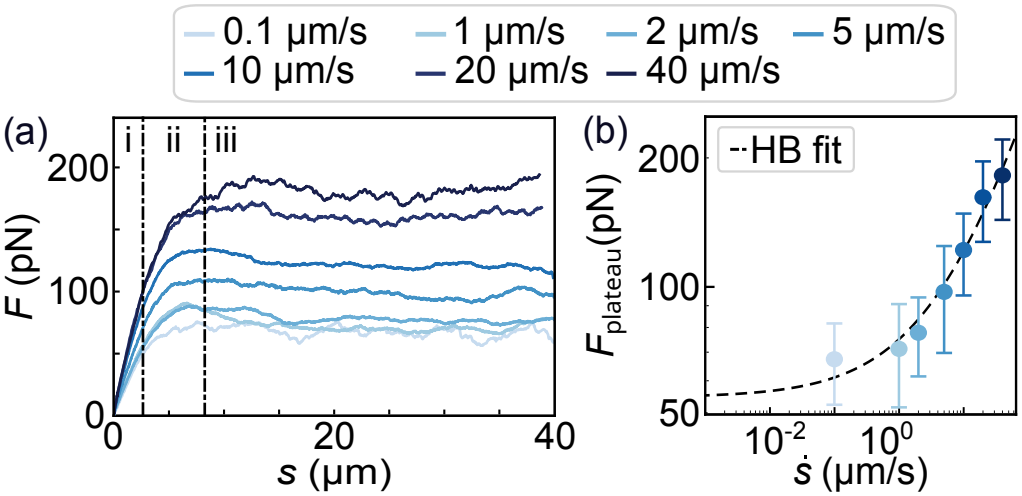
(a) Force-displacement curves for different velocities 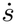 (see legend for color code) at fixed maximum displacement *s*_*max*_ = 40 *µ*m. Each curve represents the average of 9 to 30 individual measurements. The response of the MT network transitions from (i) an elastic to (ii) a pre-yielding, and finally (iii) a plastic regime. The dot-dashed lines mark the transitions between the regimes. Fig. S1 in the Supplemental Material ^11^ shows the corresponding individual measurements. (b) Log-log plot of the average force at the plateau *F*_plateau_ reached in the plastic regime (iii) against the applied velocity. The dashed line is the fitted HB model with 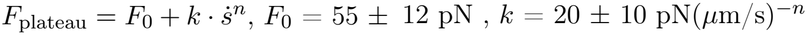 and *n* = 0.5 *±* 0.1.

To study how the material response changes with deformation amplitude under *cyclic* deformation, we perform OS measurements at a fixed *f* = 1 Hz while varying *A* from small amplitude oscillatory shear (SAOS), where *A* is comparable to *ξ*, to large amplitude oscillatory shear (LAOS), where *A* is considerably larger than *ξ*. In the data analysis we minimize the influence of transient effects by studying the changes in the energy dissipated per oscillation period *E*_*d*_. The steady state is rapidly reached in SAOS. However, a progressively larger number of oscillation cycles is needed as *A* increases (See Sec. II and Fig. S3 in the Supplemental Material^11^). For SAOS (*A ≤* 2*µ*m), the force is a sinusoidal signal with a phase shift consistent with linear viscoelastic behavior. As *A* increases toward the LAOS regime, however, the force deviates from a sinusoidal shape, indicating clear non-linear behavior [see Fig. S4(a) in the Supplemental Material^11^ for a systematic comparison].^18^ Correspondingly, the normalized elastic Lissajous-Bowditch (ELB) plots shown in Fig. 3(a) exhibit a shape that progressively deviates from the linear response ellipse for *A >* 2 *µ*m, indicating increasing non-linearity.^18,19^ To quantify the non-linear contributions, the measured force can be decomposed as:^20^

**Figure 3:**
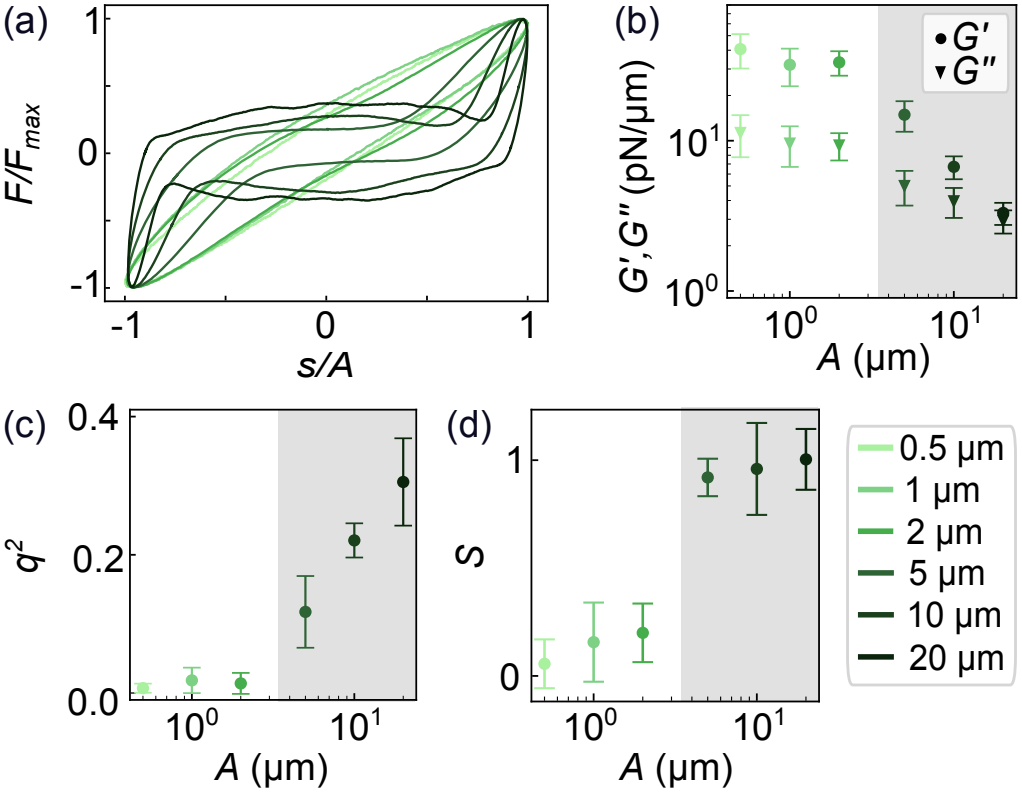
(a) ELB plot with the force *F* normalized by the maximum force reached *F*_max_ and plotted over the deformation *s*, normalized by the oscillation amplitude *A*. Each force curve represents the average of 17 to 20 individual measurements in the steady state. (b) Log-log plot of the storage and loss moduli; (c) semi-log plot of the residuals and (d) of the strain stiffening ratio plotted against *A*. In each plot, the gray shaded regions mark the LAOS regime.

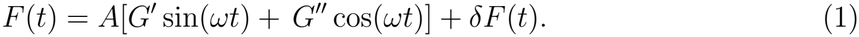

*G*^*′*^ and *G*^*′′*^ obtained from this analysis are reported in Fig. 3(b); in the SAOS regime *G*^*′*^ dominates over *G*^*′′*^, implying predominantly elastic behavior. However, as *A* increases, *G*^*′*^ decreases, and the viscous contribution *G*^*′′*^ dominates from around *A* = 20 *µ*m onward. These findings are in agreement with the expected trend of *G*^*′*^ and *G*^*′′*^ from measurements of stabilized MTs using bulk rheology, ^4^ and more generally with the behavior of shear thinning materials.^21^

The moduli *G*^*′*^ and *G*^*′′*^ discussed above only capture the linear rheological response. In the LAOS regime [shaded region in Fig. 3(b)] the response of the material becomes non-linear, and *G*^*′*^ and *G*^*′′*^ become amplitude-dependent.^18^ The remaining contribution to the response from higher harmonics can then be quantified from Eq. 1 through the normalized residuals:

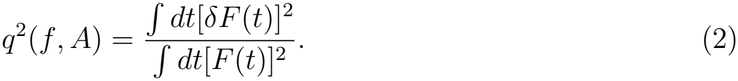

As shown in Fig. 3(c), *q*^2^ becomes non-negligible for *A >* 2 *µ*m [see Fig. S4(b) in the Supplemental Material^11^ for the full spectral analysis], suggesting that the onset of non-linearity is comparable with the one found with the SR protocol. To extract the elastic contributions in the LAOS regime, we perform a geometric analysis of ELB plots^22,23^ and obtain the tangent ratio (*G*^*′*^_*M*_) and secant ratio (*G*^*′*^_*L*_). They both correspond to the storage modulus *G*^*′*^ in the linear regime [see Fig. S4(c) in the Supplemental Material ^11^]. In the LAOS regime, they provide information about the apparent intra-cycle strain stiffening through their ratio *S*:

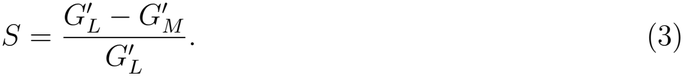

In Fig. 3(d) we observe that *S* = 0 for *A ≤* 2 *µ*m, as expected in the linear rheology regime. In LAOS (shaded region), *S* becomes of order unity, revealing an intra-cycle strain stiffening of the material. This is consistent with the force overshoots visible in the ELB plots [Fig. 3(a)], as well as the formation of secondary loops in viscoelastic Lissajous-Bowditch^24^ plots, shown in Fig. S4(d) in the Supplemental Material. ^11^ Supporting results can be obtained by evaluating the plastic dissipation ratio Φ, which quantifies how closely the response resembles perfectly plastic behavior. ^19^ It is given by

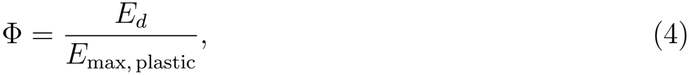

and compares the dissipated energy per cycle to the maximal dissipation *E*_max,plastic_ that would be possible in a perfectly plastic material [see Fig. S4(e) and Fig. S4(f) in the Supplemental Material^11^]. Φ increases with *A*, revealing the increasing plasticity in the response. Nonetheless, for our experimental conditions, Φ remains below 0.5, suggesting that the material response retains a viscoelastic contribution. ^19^ Finally, to probe the influence of the waveform of the drive on the results, we apply a triangular drive with maximum displacement *H*. Figure S5 in the Supplemental Material^11^ shows that for large *H* force overshoots are still observed, suggesting that qualitatively similar results can be obtained with different waveforms.

A particularly remarkable feature of the results described so far is the emergence of force overshoots in the LAOS regime, which has also been reported in bulk rheology measurements on actin networks in the presence of MTs.^25^ The local stiffening observed during large-amplitude cyclic deformation contrasts with the permanent plasticity following yielding observed during unidirectional deformation [Fig. 2(a)] suggesting a separate dynamical mechanism that emerges due to the cyclic deformation. To probe the nature of this mechanism, we track the MT density field around the bead via confocal microscopy during LAOS. The confocal scan reported in Fig. S6 in the Supplemental Material^11^ shows that, when the time-dependent force plateaus at the beginning of a “shoulder” in the time series, the MT density around the bead appears homogeneous. However, during the force overshoot a localized increase in MT density is observed in front of the bead. This suggests that the network requires a time comparable to the oscillation period of the bead to refill the depleted zone behind the bead [Fig. 4(a,i)]. Consequently, upon motion reversal, the bead moves against a reorganizing network region, as indicated schematically in Fig. 4(a,ii).

**Figure 4:**
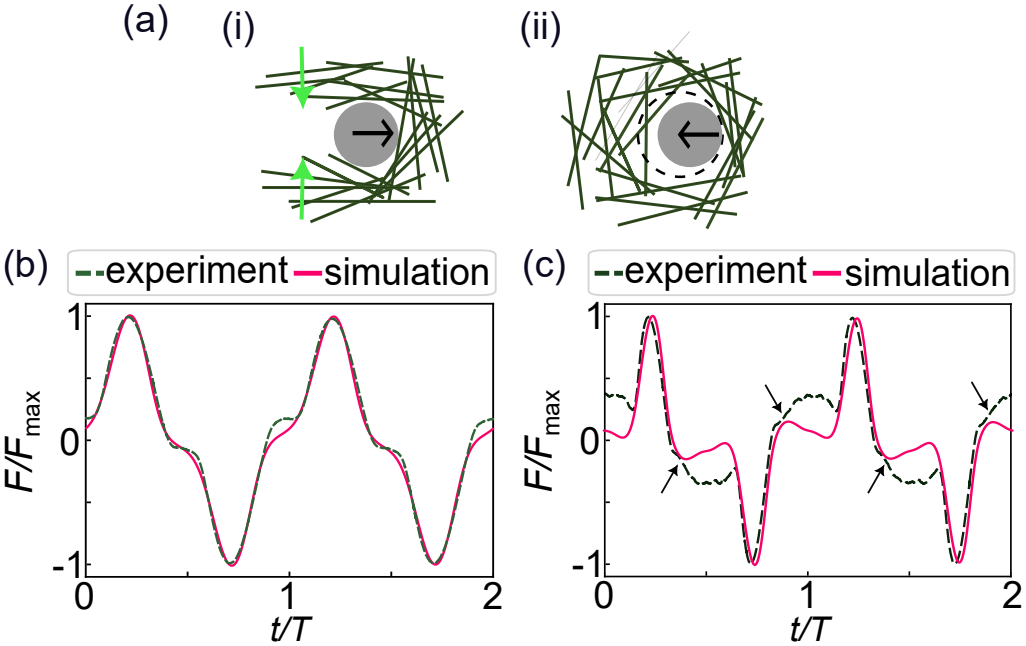
(a) Schematic representation of the MT network dynamics as modeled in Eq. 5. (i) The bead (gray) moves relative to the network (black arrow), creating a density depleted “tail” behind. The MTs (dark green) reorganize via diffusion, returning towards the depleted region (light green arrows). (ii) When the bead motion changes direction, the bead moves into a region of the network that is reorganizing due to MT diffusion. (b,c) Comparison between the experimental (green dashed line) and simulated (magenta solid line) forces during two oscillation periods for (b) *A* = 5 *µ*m, Pe = 90, and (c) *A* = 20 *µ*m, Pe = 370. Forces are normalized by the maximum *F*_max_ reached during one period; times are normalized by the oscillation period *T* . See Fig. S7(a,b) in the Supplemental Material ^11^ for simulations at other values of Pe. Black arrows in (c) point to the secondary peaks generated at high Pe.

To provide a more concrete qualitative description of the physical mechanism leading to the force shoulders and overshoots, we model the MT network as an equilibrium suspension of Brownian particles, following the Asakura-Oosawa theory ^26,27^ that treats particles as mutually non-interacting objects ^1^, but having hard interactions with the bead. We neglect hydrodynamic interactions and assume overdamped dynamics so that the MT density field *ρ*(**r**, *t*) evolves according to the Fokker-Planck equation

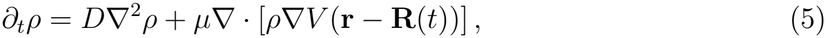

with diffusion coefficient *D* and the mobility *µ*, both taken to be constant.^30^ Using a two-dimensional geometry for simplicity, the bead center has coordinates **R**(*t*) = (0, *A* sin(*ωt*)), with the displacement occurring along the *y*-direction while the *x*-coordinate is fixed. The interaction potential *V* is taken as rising sharply as |**r** *−* **R**(*t*)| and decreases below the bead radius *a*. The resulting force **F** on the bead is then determined by the interaction force averaged over the MT density profile:

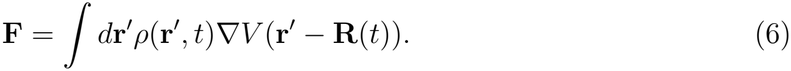

In the limit of a hard interaction potential *V* , **F** only depends on the density distribution *ρ*(**r**, *t*) at the bead surface, and vanishes when this is uniform.

Equations (5) and (6) can be non-dimensionalized as follows. First, as the equations are linear in *ρ*, the unperturbed density *ρ*_0_ only gives an overall factor in **F** that can be set to unity. Second, *µ* can be eliminated using the Einstein relation *µ* = *Dβ*, and the scale of the dimensionless interaction *βV* becomes irrelevant in the hard interaction limit. This leaves as parameters *D, a, A* and *ω*, which give as dimensionless combinations the relative oscillation frequency Ω = *ωa*^2^*/D* and the Peclet number Pe = *ωaA/D*. These control the lag time and the competition between drag-induced and diffusion-induced dk Shanay Zafari, Bibhut Sahoo and Ruben Haag for helpful discussions and Peter Luley for technical support. This work was funded by the Deutsche Forschungsgemeinschaft (DFG, German Research Foundation): Project-ID 449750155-RTG 2756, projects A2, A5 and A7. This research was conducted within the Max Planck School Matter to Life, supported by the Dieter Schwarz Foundation and the German Federal Ministry of Research, Technology and Space (BMFTR, Grant No. M526300) in collaboration with the Max Planckensity changes, respectively (see Sec. III in the Supplemental Material^11^ for further discussion). As shown in Fig. 4(b,c), varying Pe in the numerical solution of Eq. (5) allows us to qualitatively capture the behavior seen in the experimental measurements for varying *A*. For SAOS, and hence smaller Pe, the bead motion occurs on a timescale comparable to that of network diffusion, thus the density profile around the bead is only weakly perturbed during oscillations, resulting in a linear response [Fig. S7(a) in the Supplemental Material^11^]. For LAOS, Pe *≫* 1, implying that the diffusion of MTs is much slower than the movement of the bead. During the first half of each oscillation period, the bead then leaves behind a “tail” of depleted density. Since the midpoint of the oscillation is traversed twice per cycle, it becomes the most depleted region of the network. Consequently, when the bead crosses this point, the density in front of it builds up more slowly. This leads to a slower increase of force magnitude, and thus to the formation of a shoulder, as shown in Fig. 4(b). As *A* (and thus Pe) increases further, the density around the midpoint of the oscillation becomes so low that, when the bead crosses it, the density behind the bead exceeds that in front of it. This leads to a temporary decrease in the force, as shown in Fig. 4(c), and eventually to the emergence of a secondary peak at the beginning of the shoulder, which is marked by the black arrows in Fig. 4(c). The density in front of the bead increases again after passing the oscillation midpoint, leading to the force overshoots shown in Fig. 4(b,c). Simulated density profiles from SAOS to LAOS are reported in Fig. S7(c-f) in the Supplemental Material. ^11^

We note as an aside that the model above can also capture the presence of a force plateau seen in the SR protocol [Fig. 2(a,iii)], by setting 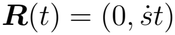. This leads to a steady state profile around the bead for large enough *t* and a constant force from Eq. (6) (see Fig. S8 in the Supplemental Material^11^), as observed experimentally in the plastic flow regime in Fig. 2(a,iii).

While the above theoretical description, which omits hydrodynamics^31^ and polymer interactions, ^32^ is clearly simplified, its results for the LAOS and SR protocols together suggest that the mechanical response of dense MT networks can be qualitatively compared to that of a dense suspension of non-interacting Brownian particles. Indeed, the model simultaneously accounts for the shoulders and force overshoots in LAOS, and for the force plateau reached in the SR protocol. It may therefore provide a simple physical explanation for the force overshoots observed in LAOS for many soft amorphous materials and yielding fluids.^25,33,34^ We caution, however, that the model represents at best the average, coarse-grained material behavior, and even then neglects the interactions between MTs and, consequently, their network structure. It therefore cannot account for the non-Newtonian behavior in SR, nor the occurrence of local plastic events. Interestingly, a preliminary analysis of the force drops from such events indicates that these have a power-law distribution for slow deformation, i.e. small 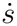, as shown in Fig. S9 and Sec. II in the Supplemental Material. ^11^ This could be an indicator of avalanche-like events,^35,36^ which we leave as an interesting topic for future research.

In conclusion, the microscale mechanical response of MT networks is qualitatively consistent with the macroscale results. ^4,6,25^ Additionally, we find that, upon yielding, MT networks behave as HB fluids under unidirectional deformation, while exhibiting local stiffening under large-amplitude cyclic deformation. Supported by confocal imaging, we propose that MTs rearrange due to diffusion and present a simple model that captures the resulting average, coarse-grained behavior of the material. We believe that this model can provide a simple physical intuition for the behavior of various soft materials. Additionally, our data on MT can provide an important baseline for introducing subsequent activity using GTP or MT-associated motor proteins, to investigate how activity influences the mechanical behavior of soft, amorphous materials.

## Acknowledgement

We thank Shanay Zafari, Bibhut Sahoo and Ruben Haag for helpful discussions and Peter Luley for technical support. This work was funded by the Deutsche Forschungsgemeinschaft (DFG, German Research Foundation): Project-ID 449750155-RTG 2756, projects A2, A5 and A7. This research was conducted within the Max Planck School Matter to Life, supported by the Dieter Schwarz Foundation and the German Federal Ministry of Research, Technology and Space (BMFTR, Grant No. M526300) in collaboration with the Max Planck Society.

## Footnotes

1 as is justified for *θ*-point polymers. ^28,29^

## References

(1) Gittes, F.; Mickey, B.; Nettleton, J.; Howard, J. Flexural rigidity of microtubules and actin filaments measured from thermal fluctuations in shape. J. Cell. Biol. 1993, 120, 923–34.

(2) Lorenz, C.; Köster, S. Multiscale architecture: Mechanics of composite cytoskeletal networks. Biophys. Rev. 2022, 3, 031304.

(3) Brangwynne, C.; MacKintosh, F.; Kumar, S.; Geisse, N.; Talbot, J.; Mahadevan, L.; Parker, K.; DE, I.; Weitz, D. Microtubules can bear enhanced compressive loads in living cells because of lateral reinforcement. J Cell Biol 2006,

(4) Lin, Y.-C.; Koenderink, G. H.; MacKintosh, F. C.; Weitz, D. A. Viscoelastic properties of microtubule networks. Macromolecules 2007, 40, 7714–7720.

(5) Pelletier, V.; Gal, N.; Fournier, P.; Kilfoil, M. L. Microrheology of Microtubule Solutions and Actin-Microtubule Composite Networks. Phys. Rev. Lett. 2009, 102, 188303.

(6) Sato, M.; Schwartz, W. H.; Selden, S. C.; Pollard, T. D. Mechanical properties of brain tubulin and microtubules. J. Cell Biol. 1988, 106, 1205–1211.

(7) Ricketts, S. N.; Ross, J. L.; Robertson-Anderson, R. M. Co-Entangled Actin-Microtubule Composites Exhibit Tunable Stiffness and Power-Law Stress Relaxation. Biophys. J. 2018, 115, 1055–1067.

(8) Yang, Y.; Lin, J.; Kaytanli, B.; Saleh, O. A.; Valentine, M. T. Direct correlation between creep compliance and deformation in entangled and sparsely crosslinked microtubule networks. Soft Matter 2012, 8, 1776–1784.

(9) Divoux, T. et al. Ductile-to-brittle transition and yielding in soft amorphous materials: perspectives and open questions. Soft Matter 2024, 20, 6868–6888.

(10) Zafari, S.; Schirra, S.; Mendozza, R.; Lambert, S.; Pajanonot, K. A. T.; Kumari, P.; Sollich, P.; Köster, S. Vimentin networks at high strains. Phys. Rev. Res. 2026, 8, 013020.

(11) See Supplemental Material [url], which includes Refs.,4,10,37–40 for details on the experimental methods and data analysis.

(12) Yusufi, B. K.; Kapelan, Z.; Mehta, D. Advances in modeling the flow of Herschel–Bulkley fluids in pipes: A review. Phys. Fluids 2025, 37, 021302.

(13) Buxbaum, R. E.; Dennerll, T.; Weiss, S.; Heidemann, S. R. F-actin and Microtubule Suspensions as Indeterminate Fluids. Science 1987, 235, 1511–1514.

(14) Bocquet, L.; Colin, A.; Ajdari, A. Kinetic Theory of Plastic Flow in Soft Glassy Materials. Phys. Rev. Lett. 2009, 103, 036001.

(15) Caggioni, M.; Trappe, V.; Spicer, P. T. Variations of the Herschel–Bulkley exponent reflecting contributions of the viscous continuous phase to the shear rate-dependent stress of soft glassy materials. J. Rheol. 2020, 64, 413–422.

(16) Mansard, V.; Colin, A.; Chaudhuri, P.; Bocquet, L. A molecular dynamics study of non-local effects in the flow of soft jammed particles. Soft Matter 2013, 9, 7489–7500.

(17) Larson, R. The Structure and Rheology of Complex Fluids; Topics in Chemical Engineering; OUP USA, 1999.

(18) Ewoldt, R. H.; Hosoi, A. E.; McKinley, G. H. New measures for characterizing nonlinear viscoelasticity in large amplitude oscillatory shear. J. Rheol. 2008, 52, 1427–1458.

(19) Ewoldt, R. H.; Winter, P.; Maxey, J.; McKinley, G. H. Large amplitude oscillatory shear of pseudoplastic and elastoviscoplastic materials. Rheol. Acta 2010, 49, 191–212.

(20) Radhakrishnan, R.; Fielding, S. M. Shear banding in large amplitude oscillatory shear (LAOStrain and LAOStress) of soft glassy materials. J. Rheol. 2018, 62, 559–576.

(21) Sim, H. G.; Ahn, K. H.; Lee, S. J. Large amplitude oscillatory shear behavior of complex fluids investigated by a network model: a guideline for classification. J. Non-Newton. Fluid Mech. 2003, 112, 237–250.

(22) Cho, K. S.; Hyun, K.; Ahn, K. H.; Lee, S. J. A geometrical interpretation of large amplitude oscillatory shear response. J. Rheol. 2005, 49, 747–758.

(23) Semmrich, C.; Larsen, R. J.; Bausch, A. R. Nonlinear mechanics of entangled F-actin solutions. Soft Matter 2008, 4, 1675–1680.

(24) Ewoldt, R. H.; McKinley, G. H. On secondary loops in LAOS via self-intersection of Lissajous–Bowditch curves. Rheol. Acta. 2010, 49, 213–219.

(25) Lin, Y.-C.; Koenderink, G. H.; MacKintosh, F. C.; Weitz, D. A. Control of non-linear elasticity in F-actin networks with microtubules. Soft Matter 2011, 7, 902–906.

(26) Asakura, S.; Oosawa, F. Interaction between particles suspended in solutions of macromolecules. J. Polym. Sci. 1958, 33, 183–192.

(27) Miyazaki, K.; Schweizer, K.; Thirumalai, D.; Tuinier, R.; Zaccarelli, E. The Asakura– Oosawa theory: Entropic forces in physics, biology, and soft matter. J. Chem. Phys. 2022, 156 .

(28) Flory, P. J. The Configuration of Real Polymer Chains. J. Chem. Phys. 1949, 17, 303–310.

(29) Zaccarelli, E.; Lu, P. J.; Ciulla, F.; Weitz, D. A.; Sciortino, F. Gelation as arrested phase separation in short-ranged attractive colloid–polymer mixtures. J. Phys. Condens. Matter 2008, 20, 494242.

(30) Marconi, U. M. B.; Tarazona, P. Dynamic density functional theory of fluids. J. Chem. Phys. 1999, 110, 8032–8044.

(31) Penna, F.; Dzubiella, J.; Tarazona, P. Dynamic density functional study of a driven colloidal particle in polymer solutions. Phys. Rev. E 2003, 68, 061407.

(32) Rauscher, M.; Domínguez, A.; Krüger, M.; Penna, F. A dynamic density functional theory for particles in a flowing solvent. J. Chem. Phys. 2007, 127 .

(33) Ewoldt, R. H.; Clasen, C.; Hosoi, A. E.; McKinley, G. H. Rheological fingerprinting of gastropod pedal mucus and synthetic complex fluids for biomimicking adhesive locomotion. Soft Matter 2007, 3, 634–643.

(34) Chattopadhyay, S.; Majumdar, S. Inter-particle adhesion induced strong mechanical memory in a dense granular suspension. J. Chem. Phys. 2022, 156, 241102.

(35) Duan, J.; Wang, Y. J.; Dai, L. H.; Jiang, M. Q. Elastic interactions of plastic events in strained amorphous solids before yield. Phys. Rev. Mater. 2023, 7, 013601.

(36) Budrikis, Z.; Castellanos, D. F.; Sandfeld, S.; Zaiser, M.; Zapperi, S. Universal features of amorphous plasticity. Nat. Commun. 2017, 8, 15928.

(37) Shen, Y.; Wu, H.; Lu, P. J.; Wang, D.; Shayegan, M.; Li, H.; Shi, W.; Wang, Z.; Cai, L.-H.; Xia, J.; others Effects of vimentin intermediate filaments on the structure and dynamics of in vitro multicomponent interpenetrating cytoskeletal networks. Phys. Rev. Lett. 2021, 127, 108101.

(38) Ricarte, R. G.; Shanbhag, S. A tutorial review of linear rheology for polymer chemists: basics and best practices for covalent adaptable networks. Polym. Chem. 2024, 15, 815–846.

(39) Virtanen, P. et al. SciPy 1.0: Fundamental Algorithms for Scientific Computing in Python. Nat. Methods 2020, 17, 261–272.

(40) Vanlier, J.; Pauszek, R.; Moldovan, D.; van den Berg, A.; Jachowski, T.; Mirone, A.; Broekmans, O.; Moerland, R.; Moyo, A.; lilfer; Lamerton, S. lumicks/pylake: v1.8.0. 2025; 10.5281/zenodo.4280788.

