## Supplemental Material for "Microtubule networks under large deformations"

E-mail: peter.sollich@uni-goettingen.de; sarah.koester@uni-goettingen.de

### Materials and methods

#### Bead passivation

To prevent nonspecific absorption of proteins to the carboxylate-modified microspheres during active microrheology (AMR) experiments, the beads, (2 $\mu$m diameter, 2% (w/v), F8827, Life Technologies, Carlsbad, CA, USA or – for confocal microscopy experiments – 5% (w/v), 490160, Kisker Biotech GmbH & Co. KG, Steinfurt, ST, DE) are passivated with $\alpha$-methoxy-$\omega$-amino polyethylene glycol ($CH_3O$˘PEG˘$NH_2$, 122000-2, Rapp Polymere, Tübingen, Germany) using 1-ethyl-3-(3-dimethylaminopropyl)carbodiimide (EDC; 22980, Thermo Fisher Scientific, Waltham, MA, USA) and N-hydroxysuccinimide (NHS; 24500, Thermo Fisher Scientific, Waltham, MA, USA), following established protocols.[1,2] Briefly, (i) The beads are washed twice in 2-(N-morpholino)ethanesulfonic acid (MES; 41320078-1, Bio World, Dublin, OH, USA) buffer; (ii) The carboxyl groups on the beads are activated by an EDC-NHS reaction; (iii) Any residual products from the activation reaction are removed through two washing cycles and the beads are resuspended in borate (0.05 M, pH 8.5; bioPLUS, 40220048, BioWorld, Dublin, OH, USA) buffer; (iv) The beads are then passivated with $CH_3O$˘PEG˘$NH_2$; (v) Finally, the beads are extensively washed to remove residuals from the passivation. The beads are resuspended in 50 mM MES buffer to a final concentration of 20 mg/mL and stored at 4$^\circ$C.

#### Preparation of stabilized microtubules

A final tubulin concentration of 7 mg/mL is required to obtain a mesh size of 350 nm.[3] To achieve this, unlabeled porcine brain tubulin (T240, Cytoskeleton, Denver, USA) is reconstituted on ice in general tubulin buffer (80 mM PIPES, 0.5 mM EGTA, 2 mM $MgCl_2$, pH 6.9) and supplemented with 1 mM guanosin-5'-triphosphate (GTP, G5884, Sigma-Aldrich, St. Louis, MO, USA) to a final tubulin concentration of 20 mg/mL. 8 $\mu$L-aliquots are snap frozen in liquid nitrogen, and stored at -80$^\circ$C. For AMR experiments, 5 $\mu$L of passivated beads in

MES buffer are centrifuged at 9000 × g for 1 minute and resuspended in 145 $\mu$L 1× M2B buffer (80 mM PIPES, 1 mM EGTA, 2 mM $MgCl_2$, pH 6.8). The beads are then further diluted at a ratio of 1:20 in 3× M2B buffer. 6 $\mu$L of the diluted beads are mixed on ice with 7 $\mu$L of unlabeled tubulin and with 7 $\mu$L of 10 mM Guanosine-5'-[($\alpha$,$\beta$)-methyleno]triphosphate (GMPCPP, NU-405, Jena Biosciences, Jena, Germany) dissolved in ultra-pure water. The final buffer composition (100 mM PIPES, 1 mM EGTA, 2.4 mM $MgCl_2$, pH 6.9) ensures stable buffering conditions and enough $Mg^{2+}$ for Mg-GMPCPP-tubulin formation. The sample is incubated on ice for 5 minutes. Then it is gently mixed, and assembled in a custom microrheology chamber for 30 min at 37°C.

#### Tubulin labeling for confocal microscopy

For confocal imaging during AMR, tubulin labeled with HiLyte Fluor488 (TL488M, Cytoskeleton, Denver, USA) is reconstituted on ice in general tubulin buffer supplemented with 1 mM guanosin-5'-triphosphate (GTP) to a final tubulin concentration of 10 mg/mL. Labeled and unlabeled tubulin are mixed to achieve a final degree of labeling of 3 % in the tubulin mix prepared as described in section B.

#### Microrheology chamber preparation

A custom-made microrheology chamber is prepared using 1 mm-thick microscopy slides (24 × 60 $mm^2$; VWR International, Radnor, PA, USA) and no. 1.5 coverslips (24 × 24 $mm^2$; VWR International) as described in Ref.[2] The glass slides and coverslips are cleaned with 2-propanol, sonicated for 45 minutes and dried with nitrogen gas. Double-sided tape (tesafix 4959, Tesa, Norderstedt, Germany) with 100 to 120 $\mu$m thickness is cut into a rectangular frame (9 × 8 $mm^2$ inner frame size) and placed on the cleaned microscope slide. 8 $\mu$L of microtubule solution are placed in the center of the frame. A hydrophobic rectangular border is drawn on the clean coverslip using a 2 mm PAP pen (Sigma-Aldrich, St. Louis, MO, USA). The chamber is then closed using the coverslip and placed on a custom-built rotor to prevent settling of the beads on the glass slides during incubation.

#### Active microrheology

AMR experiments are performed following the protocol established in Ref.[2] Data on the mechanical response of MT networks to external perturbations are collected at 78 kHz using optical tweezers (C-Trap, Lumicks, Amsterdam, The Netherlands), with a water immersion objective (60×, NA 1.2). To prevent protein degradation caused by excessive heating, the laser power is kept between 130 and 263 mW. The stiffness of the trap associated with different laser powers is measured using the power spectral density (PSD) of the thermal motion of the beads in water. This measurement is performed using the calibration option in the Lumicks Bluelake software. To prevent aberration effects during AMR experiments and influences of the chamber walls, the measurements are performed on beads located in the center plane of the chamber, at least 30 $\mu$m away from each glass surface. We employ different experimental protocols, as described in the following.

**Strain ramp (SR)** The forces are recorded while a bead is confined by the optical trap, and the nanostage is moved to maximum displacements $s_{max} = 40\ \mu$m at different constant velocities $\dot{s}$.[2]

**Oscillatory shear (OS)** The forces are recorded while a bead is confined by the optical trap, and the nanostage is oscillated in a sinusoidal manner $s = A \sin(2\pi f t)$ with varying amplitudes $A$ or frequency $f$. For $f > 2$ Hz, the oscillations are driven by the piezo mirror, due to the inertia-limited movement of the nanostage at higher frequencies.

**Triangular drive** The forces are recorded while a bead is confined by the optical trap, and the nanostage is driven following a triangular waveform with period $T = 2$ s and varying triangular height $H$.

**Confocal imaging during active microrheology** Confocal scans are recorded during AMR experiments for selected parameter sets using an optical trap (C-Trap, Lumicks, Amsterdam, The Netherlands) combined with a confocal microscope with excitation laser wavelength 488 nm. To account for the extended time required to acquire confocal scans we perform the combined AMR and imaging SR experiments at $s_{max} = 40$ $\mu$m, with $\dot{s} = 2$ $\mu$m/s. We perform the OS protocol at $A = 10$ $\mu$m and $f = 0.1$ Hz.

### Data Analysis

All data analysis is performed using self-written Python codes.

#### Strain ramp protocol

**Plastic events** Plastic events are defined as sudden drops in the force value observed during the plastic regime (Fig. 2(a,iii) in the main text). To detect these events, the raw data are smoothed using a Savitzky-Golay (SG) filter implemented via the `scipy.signal savgol_filter` function.[4] To ensure consistency across the curves recorded at different $\dot{s}$, the filter window size is set to $w_{\text{size}} = N/150$, where $N$ is the number of points in the curve, and the polynomial order is set to 3. Figure 9(a) shows representative raw and filtered force curves recorded at $\dot{s} = 1$ $\mu$m/s and 40 $\mu$m/s, respectively. Next, the local minima in the curves are detected by dividing the filtered curve into 100 non-overlapping, equal segments. Within each segment, a global minimum is then identified. The global maximum occurring between two consecutive minima is then determined. A plastic event is defined as the force drop between a local maximum and the subsequent local minimum. Only events with a force drop $\Delta F = F_{\text{max}} - F_{\text{min}} \geq 3$ pN are retained. This choice of threshold leads to robust results. Events below this threshold are disregarded to exclude noise-induced fluctuations. Finally, each force trace is manually inspected to correct for events that may have been missed or misidentified during the segmentation process. Figure 9(b) shows the identified maxima and minima for representative curves recorded at $\dot{s} = 1$ $\mu$m/s and 40 $\mu$m/s, respectively.

#### Oscillatory shear protocol

**Steady state oscillatory shear analysis** OS data acquired at $f = 1$ Hz are analyzed by disregarding the first and last 10 recorded oscillation cycles to avoid transient effects. For each amplitude $A$, the steady state is identified by monitoring the energy dissipated per cycle $E_d$ (Fig. 3). The steady state is considered reached when, for at least 20 consecutive cycles, (i) 95% of the noise-adjusted differences in energy dissipated per cycle between consecutive cycles vary by less than 1%, and (ii) the average $E_d$ differs by less than 1% from the average dissipated energy in the last 15 cycles. The final 15 steady-state oscillation cycles are averaged and used for all subsequent analyses.

**Confocal scan during OS** Confocal scans acquired during OS experiments are analyzed by correlating the spatial intensity profile with the simultaneously recorded force signal. This correlation is performed using the `plot_correlated()` function from the Lumicks Pylake package,[5] as shown in Fig. 6.

### Theory

#### Nondimensional equation for the dynamics of the MT density field

The dynamical equation for the density field $\rho$ of Brownian particles with mobility $\mu$, diffusion coefficient $D$ and subject to an external potential $V$ is obtained from the Fokker-Planck equation in the main text, repeated here for ease of reference:

$$\partial_t \rho = D\nabla^2 \rho + \mu \nabla \cdot \left[\rho \nabla V(\mathbf{r} - \mathbf{R}(t))\right]. \tag{1}$$

Using the Einstein relation $\mu = \beta D$, this equation can be rewritten as

$$\partial_t \rho = D \nabla \cdot \left[ \nabla \rho + \rho \nabla \left( \beta V(\mathbf{r} - \mathbf{R}(t)) \right) \right]. \tag{2}$$

Thus, the temperature enters only through the dimensionless combination $\beta V$. We therefore absorb the factor $\beta$ into the definition of the potential, effectively working in units where $\beta = 1$. Since the potential considered here is hard, i.e., its energy scale is much larger than $1/\beta$, this rescaling does not affect the dynamics.

We introduce the rescaled variables $\mathbf{x} = \mathbf{r}/a$, $\tau = tD/a^2$, $U(\mathbf{x}) = V(a\mathbf{x})$, and $c = \rho/\rho_0$, where $a$ is the bead radius and $\rho_0$ the unperturbed density far from the bead. Then, the nondimensional equation becomes:

$$\partial_\tau c = \nabla^2 c + \nabla \cdot \left[ c \nabla U(\mathbf{x} - \mathbf{R}(\tau)) \right], \tag{3}$$

where $\mathbf{R}(\tau) = \frac{A}{a} \sin\left(\Omega\tau\right) \mathbf{e}_y$, and $\nabla$ now indicates derivatives with respect to the nondimensional coordinates $\mathbf{x}$.

We rewrite the equations in the bead reference frame by introducing $\mathbf{x}' = \mathbf{x} - \mathbf{R}$ and obtain, dropping the prime again for brevity,

$$\partial_\tau c = \nabla^2 c + \nabla \cdot (c \nabla U) + \mathrm{Pe} \cos(\Omega\tau) \, \partial_y c, \tag{4}$$

with the Peclet number $\mathrm{Pe} = Aa\omega/D$ and the nondimensional driving frequency $\Omega = \omega a^2/D$. From the equation above, we see that $\mathrm{Pe}$ controls the “competition” between the free diffusion dynamics and the convection imposed by the bead motion, while $\Omega$ compares the timescales of driven oscillation and of diffusion over the bead length scales.

### References


(1) Shen, Y.; Wu, H.; Lu, P. J.; Wang, D.; Shayegan, M.; Li, H.; Shi, W.; Wang, Z.; Cai, L.-H.; Xia, J.; others Effects of vimentin intermediate filaments on the structure and dynamics of in vitro multicomponent interpenetrating cytoskeletal networks. *Phys. Rev. Lett.* **2021**, *127*, 108101.

(2) Zafari, S.; Schirra, S.; Mendozza, R.; Lambert, S.; Pajanonot, K. A. T.; Kumari, P.; Sollich, P.; Köster, S. Vimentin networks at high strains. *Phys. Rev. Res.* **2026**, *8*, 013020.

(3) Lin, Y.-C.; Koenderink, G. H.; MacKintosh, F. C.; Weitz, D. A. Viscoelastic properties of microtubule networks. *Macromolecules* **2007**, *40*, 7714–7720.

(4) Virtanen, P. et al. SciPy 1.0: Fundamental Algorithms for Scientific Computing in Python. *Nat. Methods* **2020**, *17*, 261–272.

(5) Vanlier, J.; Pauszek, R.; Moldovan, D.; van den Berg, A.; Jachowski, T.; Mirone, A.; Broekmans, O.; Moerland, R.; Moyo, A.; lilfer; Lamerton, S. lumicks/pylake: v1.8.0. 2025; https://zenodo.org/doi/10.5281/zenodo.4280788.

### Supplementary figures

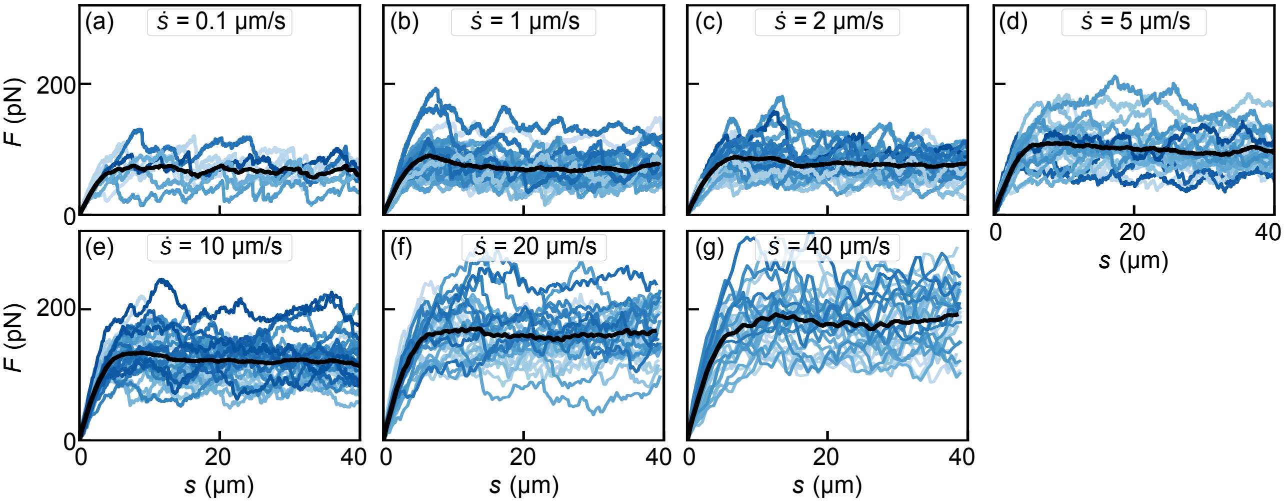


Figure 1: Force-displacement plots, individual measurements, for $s_{max} = 40$ $\mu$m and $\dot{s}$ = (a) 0.1 $\mu$m/s, (b) 1 $\mu$m/s (c) 2 $\mu$m/s, (d) 5$\mu$m/s, (e) 10 $\mu$m/s, (f) 20 $\mu$m/s, (g) 40 $\mu$m/s. The black lines denote the average curves, as shown in Fig. 2a in the main text.

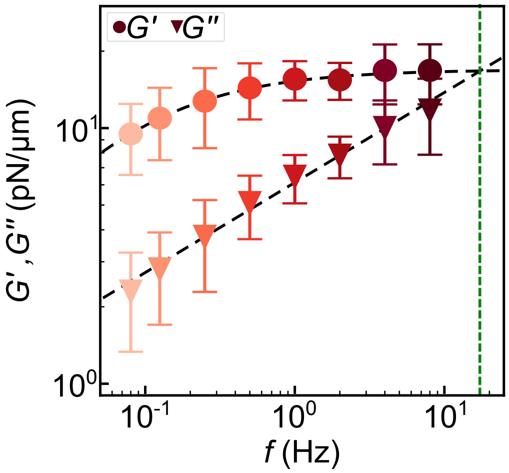


Figure 2: Measured $G'$ (circles) and $G''$ (triangles) using the OS protocol at fixed $A = 5$ $\mu$m and varying $f$. $G'$ and $G''$ are fitted (black dashed lines) over the experimental range [0.08 - 8] Hz with a saturating power-law ($G' = G'_0 f^n/(f^n + f_c^n)$ where $G_0$ is the plateau value, $n$ is the exponent of the power law and $f_c$ is the frequency at which $G' = G'_0/2$) and a power-law ($G'' = G''_0 f^m$, where $G''_0$ is the prefactor and $m$ is the exponent), respectively. The fits are then extrapolated to higher frequencies to estimate the crossover point $f_{\text{crossover}} = 17$ Hz (green dashed line).

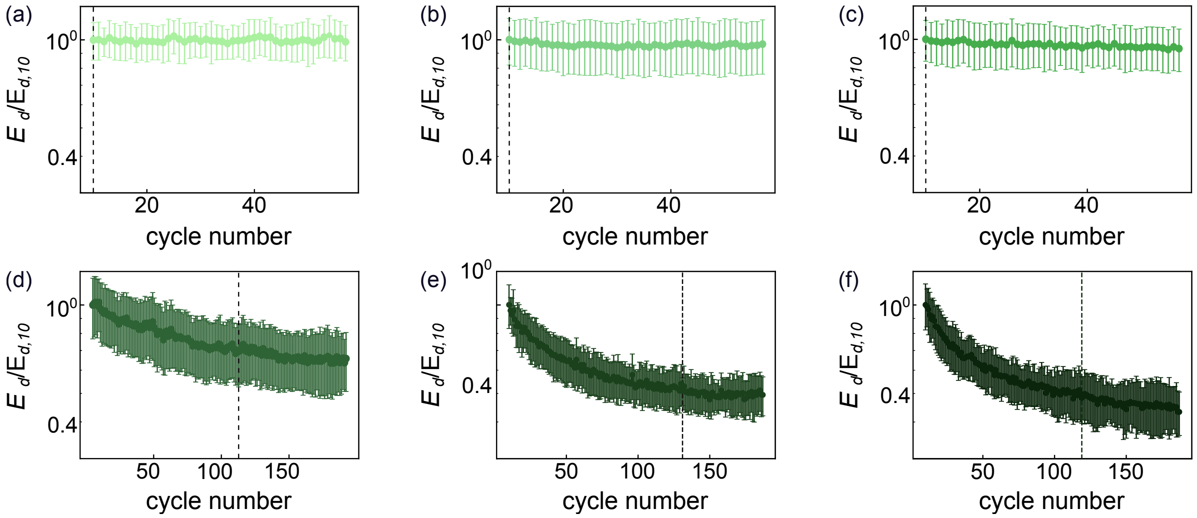


Figure 3: Semi-log plots of the average energy dissipated per oscillation period $E_d$ normalized by the energy dissipated during the 10th oscillation period $E_{d,10}$ against the cycle number for the SAOS regime, (a) $A = 0.5$ $\mu$m, (b) $A = 1$ $\mu$m, (c) $A = 2$ $\mu$m; and the LAOS regime, (d) $A = 5$ $\mu$m, (e) $A = 10$ $\mu$m, (f) $A = 20$ $\mu$m. The black dashed lines mark the beginning of the steady state.

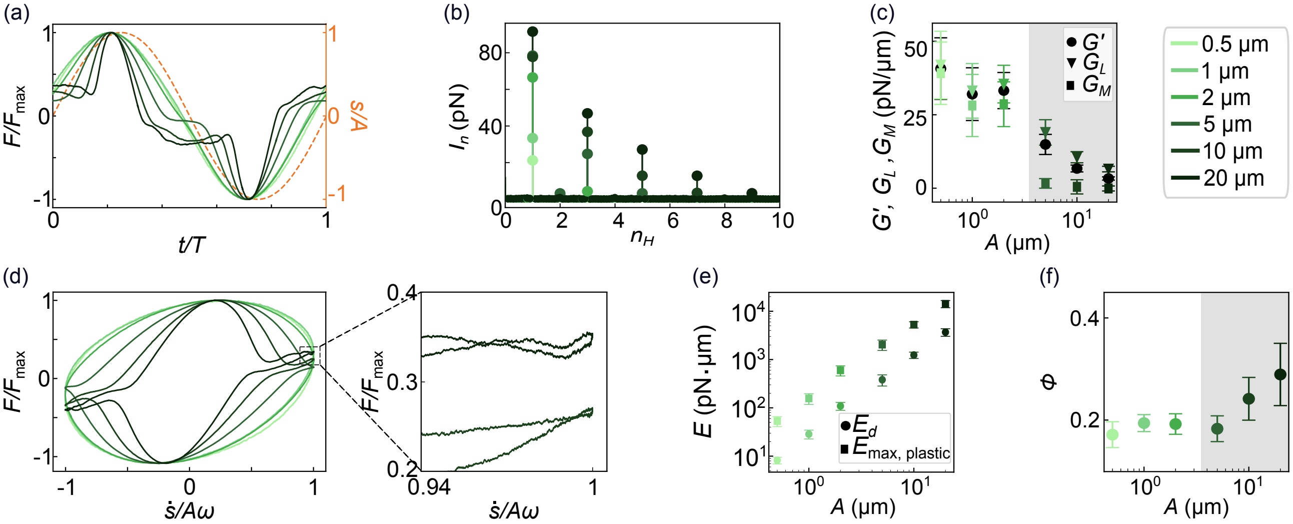


Figure 4: Results from measurements using the OS protocol at fixed $f = 1$ Hz. (a) Normalized forces ($F/F_{\max}$) plotted over one oscillation period ($t/T$) overlaid with the normalized sinusoidal displacement ($s/A$) input signal (orange dashed line). Each force curve represents the average steady state signal of 17 to 20 individual measurements. (b) Intensities of the contributing Fourier components $n_H$. (c) Semi-log plot of $G'$ (black circles), $G'_L$ (triangles) and $G'_M$ (circles) against $A$. The gray shading marks the LAOS regime. (d) Left: Normalized average viscoelastic Lissajous-Bowditch plots. $F$ is normalized by the maximum force reached in the period $F_{\max}$, $\dot{s}$ is normalized by the maximum velocity $A\omega$, with $\omega = 2\pi f$. Right: Detailed view of the “secondary loop” observed for high absolute values of $\dot{s}/(A\omega)$ for $A = 10$ $\mu$m and $A = 20$ $\mu$m. (e) Log-Log plot of the energy dissipated during the last oscillation cycle. Circles: energy loss evaluated from the area enclosed in the ELB plots ($E_d$). Squares: the expected dissipated energy if the material behaved as a perfectly plastic material, evaluated as $E_{\text{max,plastic}} = 4F_{\max}A$. (f) Semi-log plot of the evaluated perfect plastic dissipation ratio $\Phi$. The gray shading marks the LAOS regime.

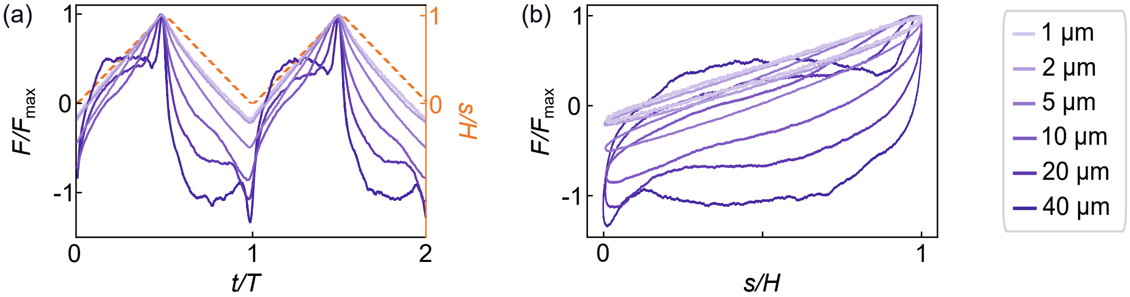


Figure 5: Results from measurements using the triangular drive protocol of period $T = 2$ s and varying triangular height $H$. (a) Normalized forces ($F/F_{\max}$) plotted over two rescaled periods ($t/T$) overlaid with the normalized ($s/H$) input signal (orange dashed line). (b) Corresponding normalized ELB plots. Each curve represents the average of 29 or 30 individual measurements.

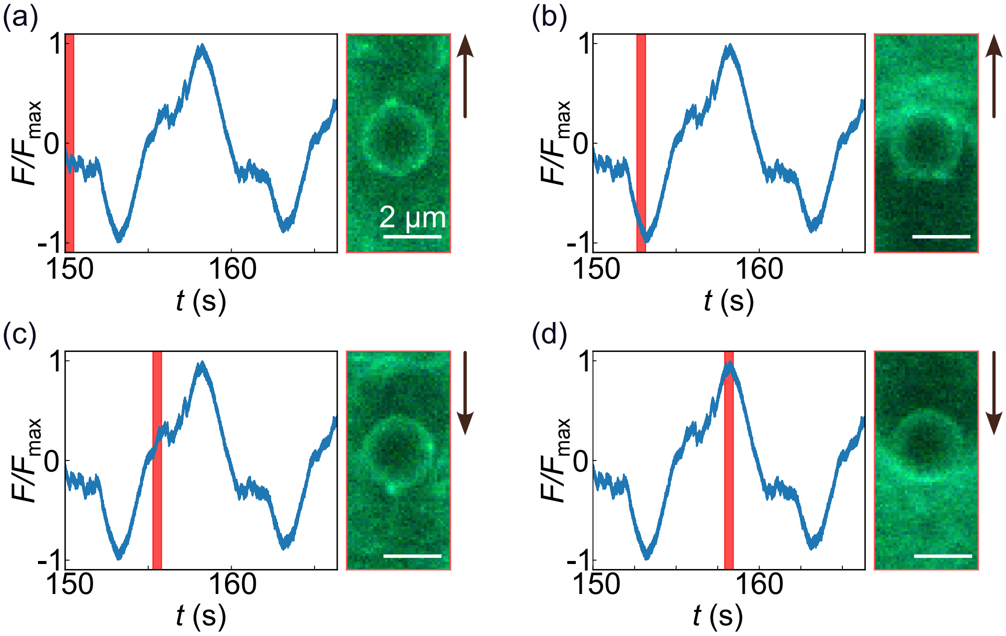


Figure 6: Force normalized by the maximum force reached within one period ($F/F_{\max}$) plotted against time, alongside the corresponding confocal scans acquired using the OS protocol with $A = 10\ \mu$m and $f = 0.1$ Hz. On the left hand side of each panel the force region marked in red corresponds to the time needed to acquire the confocal frame, shown on the right hand side of each panel. The black arrow points to the direction of bead motion in each frame. (a,c) During the “shoulder” phase, the density of MTs around the bead appears uniform. (b,d) When the force “overshoot” is reached, the MT density in front of the bead increases.

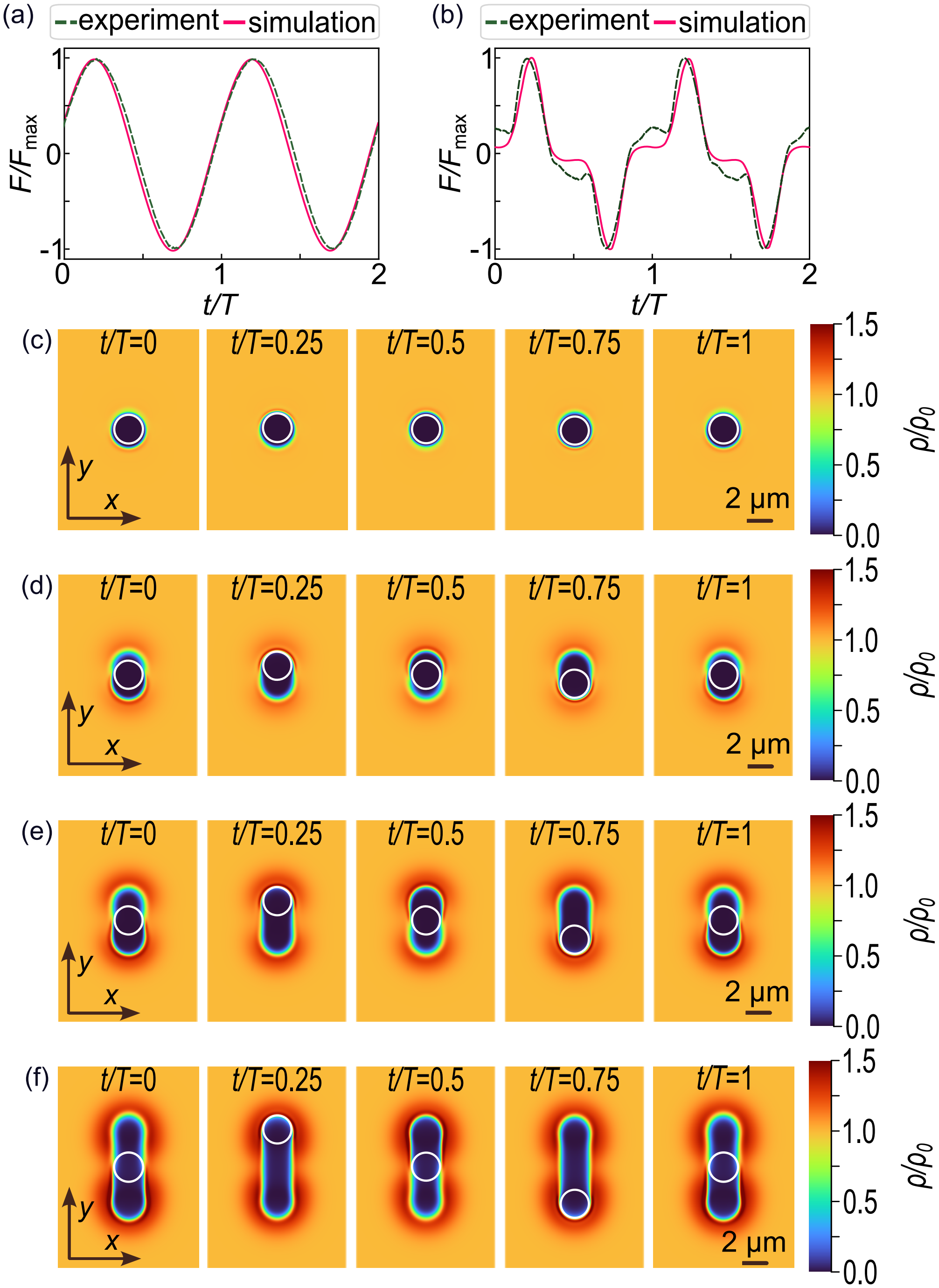


Figure 7: (a,b) Comparison between the experimental (green dashed line) data, obtained using the OS protocol at fixed $f = 1$ Hz, and simulated (magenta solid line) forces during two oscillation periods for (a) $A = 0.5\ \mu$m, Pe = 14, and (b) $A = 10\ \mu$m, Pe = 191. Forces are normalized by the maximum force $F_{\text{max}}$ reached during one period and times are normalized by the period $T$. (c-f) Heatmaps of the MTs density field $\rho$ around the oscillating bead (white circle) for (c) Pe = 14, (d) Pe = 90, (e) Pe = 191 and (f) Pe = 370, over one oscillation period, at five equally spaced time points. The times are normalized by the oscillation period $T$ and the densities are normalized by the unperturbed density value $\rho_0$, which is taken far from the bead and thus remains constant in time.

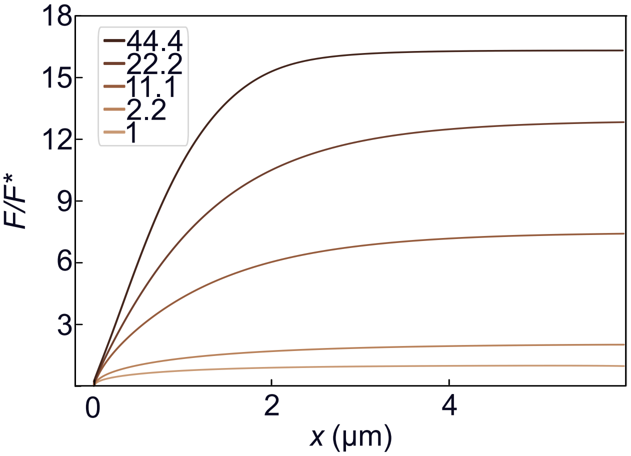


Figure 8: Simulated force for the SR protocol at different Pe (see legend for color code). The forces $F$ are normalized by the plateau value of the force obtained for Pe = 1, labeled as $F^*$.

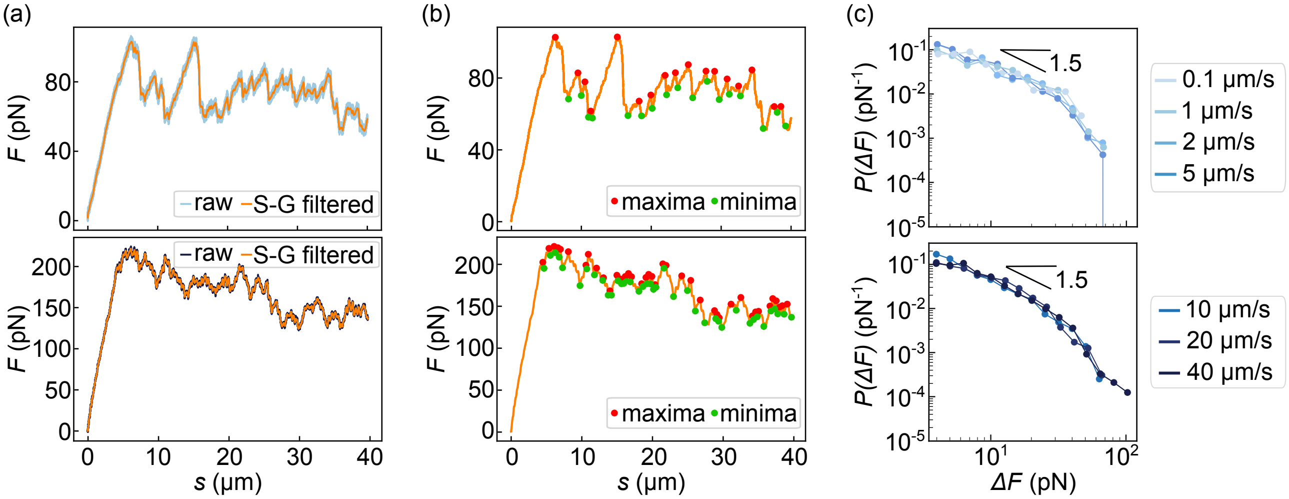


Figure 9: (a) Raw and SG-filtered example data of an individual measurement obtained using SR protocol for $\dot{s} = 1\ \mu m/s$ (top) and $\dot{s} = 40\ \mu m/s$ (bottom). (b) Detected maxima and minima for the example data. (c) Probability density function of the force drops $\Delta F$; top panel: slow velocities ($\dot{s} = 0.1, 1, 2, 5\ \mu m/s$) and bottom panel: fast velocities ($\dot{s} = 10, 20, 40\ \mu m/s$).
